# Polymer-Lipid Hybrid Artificial Cells with Enhanced Durability for Biosensing

**DOI:** 10.64898/2026.12.04.771507

**Authors:** Yusei Sato, Shivendra Singh, Calum MacRae, Satoshi Nanjo, Stephen P. Muench, Hiroaki Suzuki, Stephen D. Evans, Yutetsu Kuruma, Paul A. Beales

## Abstract

Bottom-up construction of artificial cells by assembling defined components within lipid vesicles provides a direct approach to elucidating the principles that underlie living systems. Although artificial cell technology is advancing rapidly, particularly toward biomedical applications, the mechanical fragility of lipid membranes remains a major obstacle to practical use. Here, we constructed highly stable, monodispersed artificial cells enveloped by polymer-lipid hybrid membranes using microfluidic fabrication. However, this fabrication route inherently leaves residual oil between the inner and outer leaflets, which precludes the incorporation of functional membrane proteins. We found that spontaneous dewetting of this residual oil can be controlled by tuning the solvent composition of the lipid/polymer mixture or by selecting the polymer species. Dewetting converts the hybrid membrane into a partially oil-free lipid–polymer bilayer in which alpha-hemolysin remains fully functional. The resulting hybrid vesicles were more stable than lipid vesicles in the presence of serum and retained their integrity for over two months in refrigerated storage. Surprisingly, cell-free expression of green fluorescent protein was approximately two-fold enhanced in hybrid vesicles compared to their lipid counterparts. Exploiting the restored alpha-hemolysin transport capability, we demonstrated artificial cells that initiate internal gene expression in response to IPTG taken up through the nanopores from the external medium. This hybrid membrane–based artificial cell system offers potential as a robust platform for applications such as toxin sensing and point-of-care diagnostics.

## Introduction

Artificial cells (or synthetic cells) are assemblies of non-living molecules into cell-like structures that replicate one or more features of living matter.^1, 2^ As minimal, biomimetic systems, they can inform our understanding of biology.^3^ Furthermore, artificial cells have significant potential as highly functional soft materials in applications such as therapeutics,^4^ diagnostics^5^ and environmental remediation.^6^ For artificial cells to realise their innovation potential, they must be engineered to meet the critical quality attributes required by the target technology.^7^ One key attribute across applications and industry sectors is the product’s stability and durability under appropriate storage and operating conditions.^8^ Many artificial cell designs utilise a confining lipid membrane, where lipid-based systems are known for their fragility and limited long-term stability.^9^ Therefore, enhanced durability is pivotal to the prospects of artificial cells in solving industry challenges.

Crucially, artificial cells are not limited to existing biology. Biological components can be combined with synthetic prostheses to deliver enhanced properties and functions that extend beyond those found in nature.^10^ These “bionic” artificial cells broaden the engineering parameter space, enhancing the feasibility of achieving the desired performance. One strategy to overcome the stability challenges of lipid-based systems has been to create blends with synthetic block copolymers.^11, 12^ Block copolymer membranes are more elastic and tougher than lipid membranes,^13^ have higher viscosity,^14^ but can be designed to have similar structures and dimensions.^15^ The resultant hybrid membranes combine the enhanced durability of block copolymer membranes with the biofunctionality of lipid membranes that assist in creating suitable membrane environments for functional inclusions such as integral membrane proteins **(Fig. 1A)**.^16^ Hybrid membranes have already been demonstrated to enhance the functional lifetime of membrane proteins^17^, enhance membrane stability in complex media for nanopore biosensing technologies^18^ and improve the stability of vesicle nanomedicines during pharmaceutical sterilisation and storage processes^19^.

**Figure 1.**
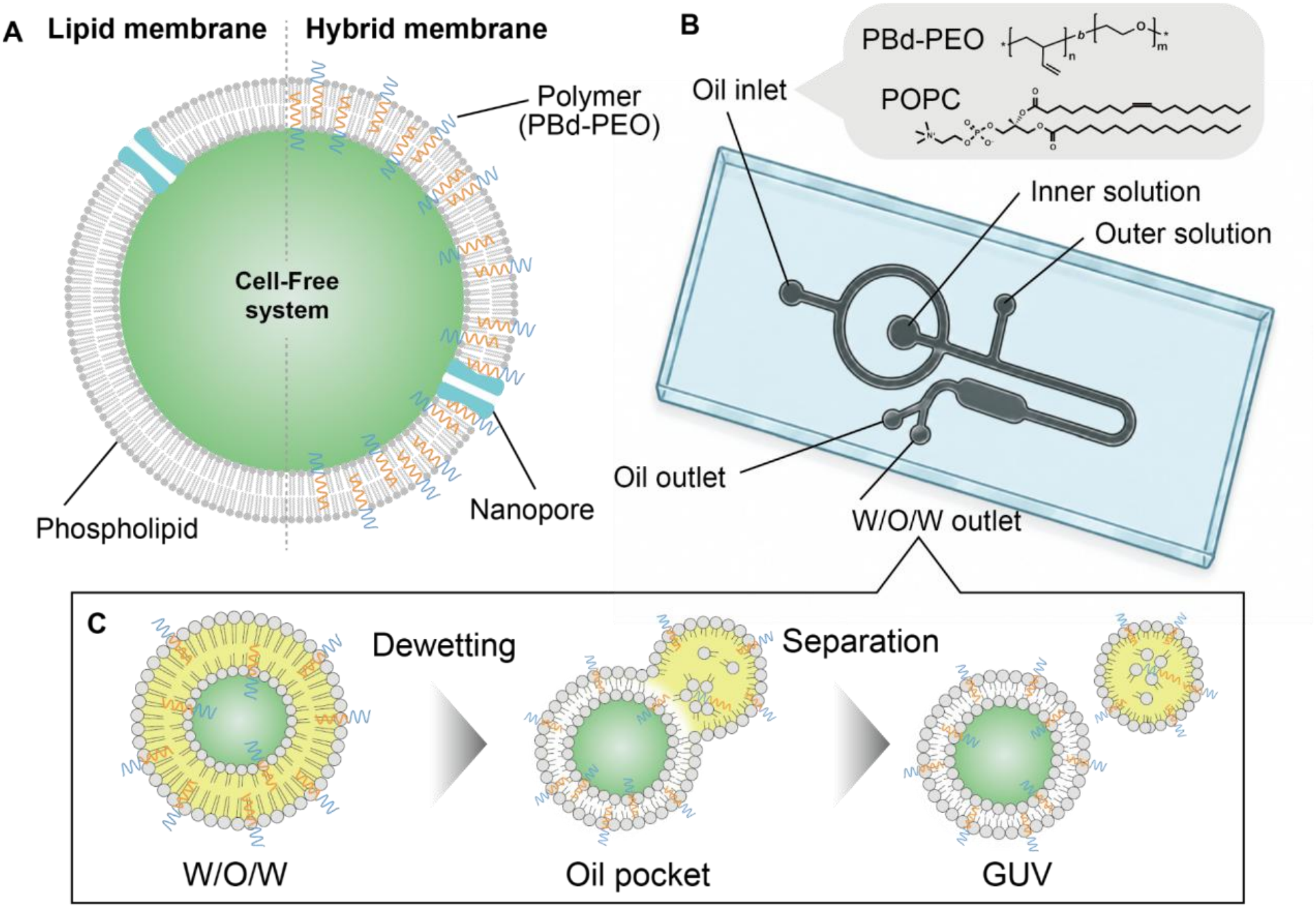
Illustration of hybrid vesicle formation using a microfluidic device. **A)** Schematics of lipid membrane and hybrid vesicle structures: the lipid membrane consists solely of phospholipids, whereas the hybrid membrane consists of phospholipid and polymer. Both vesicle types have the potential to encapsulate a cell-free system and incorporate nanopores within the membrane. **B)** Illustration of the microfluidic device used in this study. The device has three inlet channels for the oil, inner solution, and outer solution, and two outlet channels for oil waste and water-in-oil-in-water (W/O/W) emulsions. **C)** Transition from a W/O/W emulsion to a giant unilamellar vesicle (GUV) through dewetting and separation processes. Yellow and green indicate the oil and internal aqueous phases, respectively.

The application of hybrid membranes to artificial cell technologies has so far been limited. Artificial cells are usually manufactured using emulsion-based methods that provide efficient encapsulation of biomolecular machinery in microscale vesicles.^20^ Only a limited number of reports have described preparing microscale hybrid vesicles using emulsion-based approaches such as droplet-interface transfer^21^ and microfluidics^22^, with a focus on asymmetric membranes. Here, we develop protocols for microfluidic manufacture of artificial cells composed of phospholipid 1-palmitoyl-2-oleoyl-*sn*-glycero-phosphocholine (POPC) and the diblock copolymer polybutadiene-block-poly(ethylene oxide) (PBd-*b*-PEO), adapting a previously reported microfluidics method **(Fig. 1B and C)**.^23^ Cell-free expression of α-hemolysin inside these artificial cells functionalises their membranes with transmembrane pores, demonstrating the formation of a biofunctional membrane. We show that these hybrid vesicles have improved stability compared to lipid-based systems under both long-term storage conditions and in the presence of serum proteins. We further develop these hybrid artificial cells to demonstrate a functional gene circuit, showing that these systems support transmembrane communication coupled with complex biomolecular function. This work highlights the potential of hybrid membranes to enhance artificial cell stability, demonstrating the viability of these systems for biotechnology applications.

## Results

### Difficulty in hybrid vesicle formation by the emulsion-transfer method

The emulsion-transfer method is commonly used to prepare giant unilamellar vesicles (GUVs) and artificial cells encapsulating biochemical systems.^24^ In this method, water-in-oil droplets are first formed with a drop of aqueous solution and lipid-dissolving mineral oil, and layered onto an external solution with matching osmotic pressure. Upon centrifugation, the droplets pass through the interface between the oil and the external solution, resulting in the formation of GUVs composed of a lipid bilayer within the external solution **(Fig. S1)**. We first tested whether this method can be applied to form hybrid membrane vesicles, as it can for lipid membrane vesicles. When 50 mol% of PBd-*b*-PEO polymer (1.2 kDa-*b*-0.7 kDa), which we will refer to as the long-chain polymer (LCP), was introduced into the oil solution with 50 mol% POPC, we could not observe any vesicle formation after centrifugation **(Fig. 2A)**. This was the same when the polymer concentration was reduced to 20 mol% or 10 mol% **(Fig. S2)**. Since droplet formation in the oil phase proceeded normally, we inferred that the passage of water-in-oil droplets through the interface during centrifugation did not occur as intended. Next, we examined squalene, toluene, and octanol, which have lower viscosity than the mineral oil used for the lipid-dissolving oil phase, and tested whether they were effective for vesicle formation **(Fig. S3)**. When mineral oil or squalene was used as the oil phase, lipid vesicles (100 mol% POPC) formed well as usual, but hybrid vesicles (50 mol% polymer) did not. We found that lipid vesicles were formed when toluene or octanol was used, but their production efficiency was markedly reduced. When octanol was used, hybrid vesicles did form, but productivity remained severely limited. We therefore concluded that the emulsion-transfer method is not suitable for forming hybrid vesicles containing PBd-*b*-PEO polymer.

**Figure 2.**
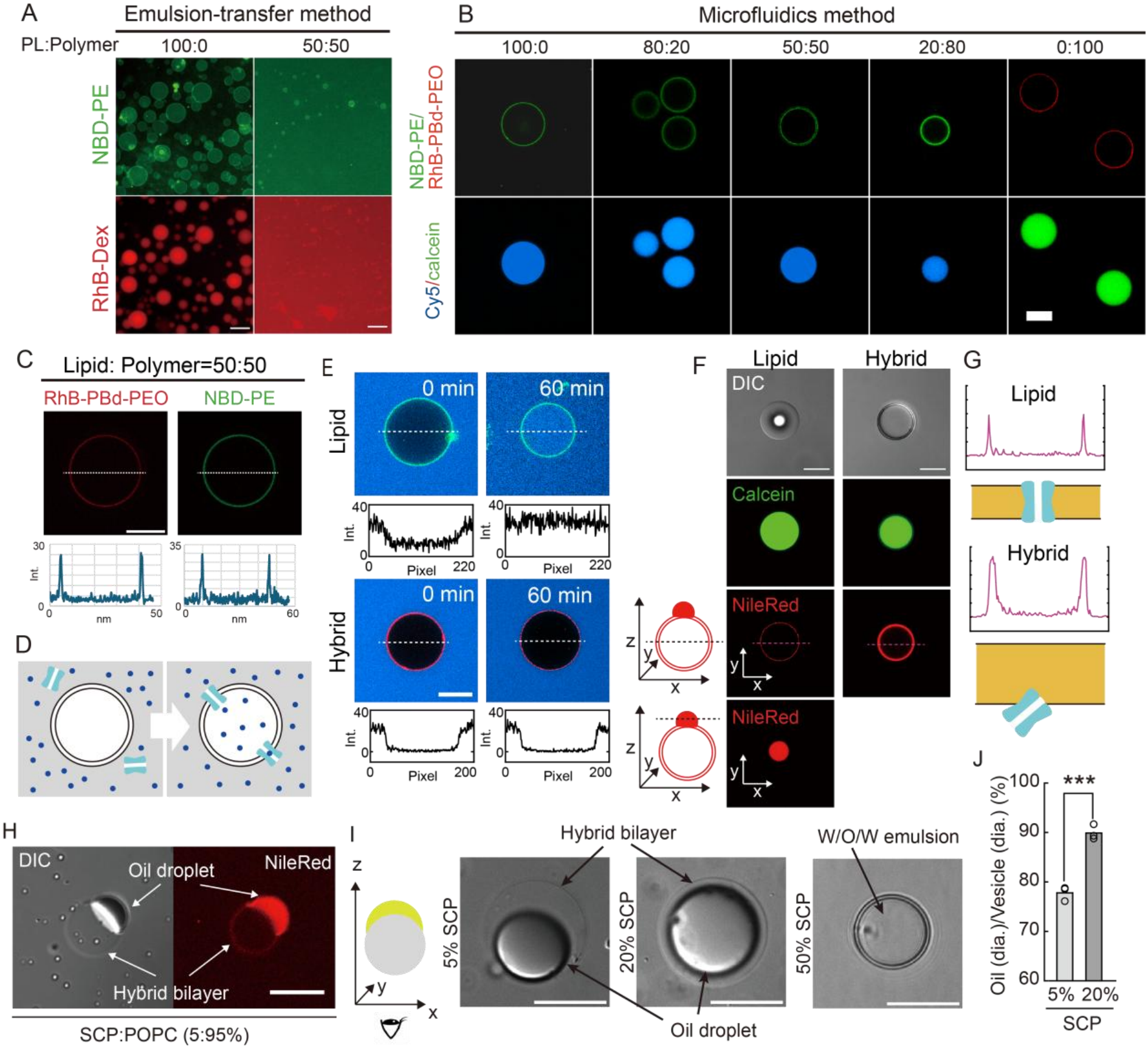
Microfluidic hybrid vesicle formation. **A)** Failure of hybrid vesicles formation by the emulsion-transfer method. Using 50 mol% polymer inhibited vesicle formation by the emulsion-transfer method. NBD-PE and RhB-Dex were used to stain the membrane and internal aqueous phase, respectively. Scale bar: 50 µm. **B)** Hybrid vesicle formation using the microfluidics device. Hybrid vesicles were formed at various phospholipid (PL)-to-polymer ratios. NBD-PE and Cy5 were used to stain the membrane and internal aqueous phase, respectively. **C)** Distribution of phospholipid and polymer in a hybrid vesicle membrane. Hybrid vesicles were formed with 50 mol% POPC and 50 mol% long-chain polymer (LCP). RhB-PBd-PEO and NBD-PE served as fluorescent markers for the polymer and phospholipid, respectively. Fluorescent intensities along the dashed lines are shown below images. Scale bar:20 µm. **D)** Illustration of membrane permeation of small molecules via α-hemolysin incorporation (cyan color). **E)** Cy5 permeation into lipid and hybrid vesicles. Fluorescence intensity profiles (white dashed lines) are shown below each image. Scale bar:20 µm. **F)** Comparison of hybrid vesicle and dewetted lipid vesicle. Nile Red and calcein were used to stain lipid (oil) and internal aqueous phase, respectively. Different z-axis layers of the vesicles were imaged in the Nile Red channel. DIC: differential interference contrast. Scale bar:20 µm. Fluorescent intensities along the red dashed lines are shown in **(G)**, together with an explanation of membrane thickness and α-hemolysin localization. **(H)** Dewetted hybrid vesicles. 5 mol% short-chain polymer (SCP) was used for hybrid vesicle formation. Oil droplets and formed hybrid bilayer are indicated by arrows. Vesicle and oil droplet are stained with Nile Red. Scale bar: 20 µm. **(I)** Hybrid vesicles formed with 5, 20, or 50 mol% SCP. The schematic of the vesicle observation is illustrated on the left, where an oil droplet is shown by yellow. Oil droplets and formed hybrid bilayer are indicated by arrows. Scale bar: 20 µm. **(J)** The ratio of the oil droplet diameter to the vesicle diameter. The diameter of vesicles and oil droplets of 5 mol% and 20 mol% hybrid vesicles were measured by ImageJ and those ratios were compared. Statistical analysis was performed on three individual vesicles shown as circles. *** indicates *p*<0.001.

### Microfluidic hybrid vesicle formation

In a previous study, we developed a custom-designed microfluidic device (hereafter referred to as the “U-device”) capable of forming vesicles on the scale of several tens of microns in a reproducible manner (**Fig. 1B** and **Fig. S4**).^23^ Unlike the emulsion-transfer method, this microfluidic approach does not require centrifugation, therefore we expected it to be advantageous for the formation of hybrid vesicles. Using the U-device, we tried to form hybrid vesicles by varying the polymer concentration. The results showed that uniformed hybrid vesicles were formed at all polymer concentrations from 0 to 100 mol% at approximately 30 µm in diameter **(Fig. 2B and Fig. S5)**. Dual-color imaging using rhodamine B-labeled PBd-*b*-PEO (RhB-PBd-PEO) and NBD-labeled phosphoethanolamine (NBD-PE) showed that, at a POPC:polymer ratio of 50:50 mol%, the fluorescent lipid and polymer were equally distributed across the vesicle membrane **(Fig. 2C and Fig. S6)**. This suggests that phospholipids and PBd-*b*-PEO polymers are homogeneously mixed without phase separation, forming vesicles with no visible domain structure or aggregations. Therefore, we succeeded in preparing hybrid vesicles containing the polymers by shifting from the emulsion transfer method to a microfluidics-based preparation method. Although we successfully formed hybrid vesicles, the resulting structures are not true bilayer vesicles but water-in-oil-in-water (W/O/W) double emulsions **(Fig. 1C)**, as shown in the following section.

### Effect of membrane thickness on membrane protein function

The W/O/W double emulsion contains an oil layer between the amphiphilic membrane layers, resulting in an abnormally thick membrane. To verify this, we added the pore-forming protein α-hemolysin (αHL) and observed the influx of a fluorescent dye into the vesicle interior **(Fig. 2D)**. αHL assembles into a homoheptamer and forms a pore by inserting its β-barrel transmembrane domain into the membrane.^25^ Therefore, when the membrane thickness greatly exceeds the typical 5 nm of a lipid bilayer, αHL cannot adopt its proper structure within the membrane and is unable to form a pore. When αHL was supplied, the thin-layer lipid vesicle with 100 mol% POPC incorporated the external dye, reaching equilibrium between the vesicle interior and exterior within 60 min. In contrast, the hybrid vesicle showed almost no dye uptake after 60 min **(Fig. 2E**). These results suggest that the hybrid vesicles formed via microfluidics possess thick membranes and are, in fact, W/O/W emulsions. Subsequently, we further analyzed the lipid vesicles and hybrid vesicles using the lipophilic fluorescent dye Nile Red that stains lipid membranes and oil droplets. The results show that, in lipid vesicles, dewetting of the oil phase from the membrane was observed, accompanied by formation of a thinner lipid bilayer phase (**Fig. 2F)**. In contrast, no such dewetting was observed in hybrid vesicles; instead, both DIC and Nile Red fluorescence images showed vesicles with a uniformly thicker membrane. These differences in membrane thickness were further confirmed by measuring membrane fluorescent intensities in lipid and hybrid vesicles **(Fig. 2G),** indicating that the membrane of hybrid vesicles are much thicker than those of the lipid vesicle. Based on these results, we concluded that hybrid vesicle membranes containing PBd-*b*-PEO polymer remain thick because dewetting of the oil phase does not occur; consequently, αHL cannot be correctly incorporated into the membrane, preventing pore formation. The absence of dewetting is attributed to the polymers within the lipid bilayer retaining oil between the bilayer leaflets due to compatible solubility parameters between polybutadiene and squalene hydrocarbons, thereby preventing the unidirectional expulsion of oil driven by interfacial tension leading to lipid-layer zipping—a phenomenon typically observed in lipid vesicles **(Fig. S7)**.

### Induction of dewetting in hybrid vesicles

To induce dewetting of the oil phase in hybrid vesicles, we first examined a short-chain polymer (SCP) composed of shorter hydrophilic and hydrophobic blocks: PBd-*b*-PEO (0.65 kDa-*b*-0.5 kDa) **(Table S1)**. We observed that dewetting occurred in hybrid vesicles consisting of 95 mol% POPC and 5 mol% SCP **(Fig. 2H)**. This was also true when 20 mol% SCP was used, where the oil droplet that formed was located at the top of the vesicle due to its lower density **(Fig. 2I)**. In contrast, no dewetting was observed with 50 mol% SCP, and the W/O/W structure remained intact. The ratio of oil droplet diameter to the hybrid vesicle diameter was larger at 20% SCP than at 5 mol% SCP **(Fig. 2J and Fig. S8**). These results suggest that SCP promotes dewetting at moderate concentrations (5-20 mol%), whereas at higher concentrations it increases the amount of residual oil, which in turn prevents dewetting.

Next, we examined how the composition of the oil phase, which dissolves lipid and polymer, affects dewetting using the long-chain polymer (LCP), which was employed in **Fig. 2C**, **E**, and **F**. The ratio of octanol to squalene in the oil phase was varied. The aim here was to reduce the compatibility between the oil phase and the polybutadiene block of the copolymer, increasing interfacial tension to drive dewetting. As anticipated, when 50 mol% LCP was used, we found that the lower squalene concentrations were associated with a stronger tendency toward dewetting, and complete dewetting of the oil phase was observed when 100% octanol was used **(Fig. 3A and Fig. S9)**. The use of 100% octanol, however, resulted in significantly reduced populations of hybrid vesicles **(Fig. 3B)**. Therefore, we employed 80% octanol and 20% squalene as the oil phase composition for further studies, as this led to significant hybrid vesicle populations with partial dewetting of the oil phase. This was also true when 50 mol% SCP was used for hybrid vesicles, showing the formation of a thin hybrid membrane and effective dewetting **(Fig. 3C)**. 3D image analysis clearly demonstrated that the formed oil droplet is positioned like a cap on top of the hybrid vesicle **(Fig. 3D)**.

**Figure 3.**
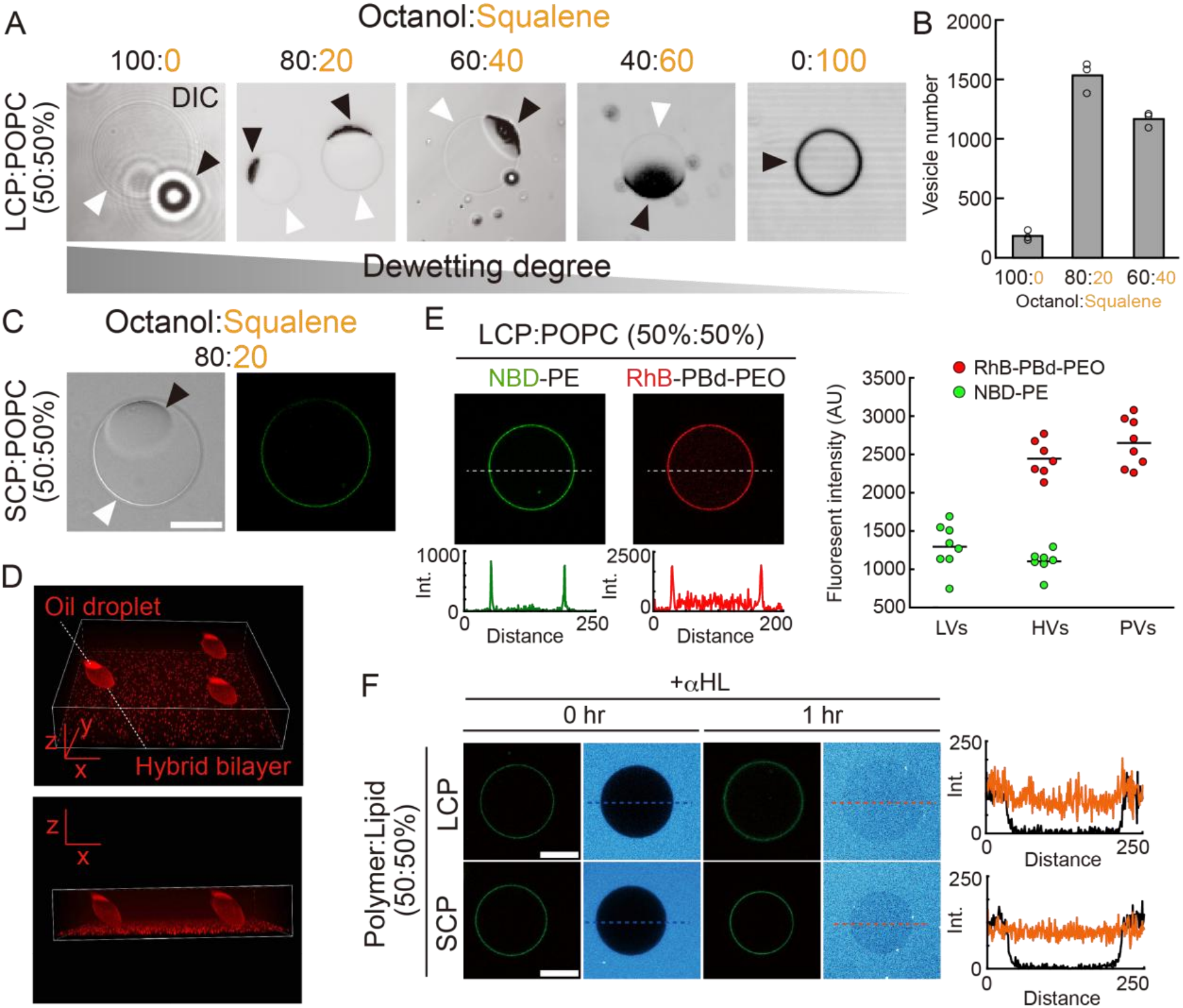
Dewetting in hybrid vesicles. **A)** Degree of dewetting at different solvent compositions. Hybrid vesicles consisting of 50 mol% POPC and 50 mol% long-chain polymer (LCP) were formed by microfluidics using different octanol-to-squalene ratios as the lipid-dissolving oil. Oil droplets formed by dewetting and the resulting thin hybrid bilayer are indicated by black and white arrowheads, respectively. **B)** Vesicle population across different solvent compositions. **C)** Images of the dewetted hybrid vesicle induced using short-chain polymer (SCP). Hybrid vesicles were formed with 50 mol% SCP and 50 mol% POPC with octanol:squalene (80:20 %). Vesicles were stained with NBD-PE. Oil droplets and the hybrid bilayer are indicated by black and white arrowheads, respectively. Scale bar: 20 µm. **D)** 3D images of dewetting hybrid vesicles. Formed droplets and hybrid membranes are indicated by white dashed lines. The x, y, and z axes are described in the images. **E)** Distribution of lipid and polymer on dewetting hybrid vesicle. Hybrid vesicle was formed with 50 mol% LCP and 50 mol% POPC. NBD-PE and RhB-PBd-PEO were used as fluorescent markers of lipid and polymer, respectively. The fluorescent intensities on the white dashed lines are shown below images, and the statistical analysis of lipid vesicles (LVs), hybrid vesicles (HVs), and polymer vesicles (PVs) are shown on the right. **F)** Membrane permeation of fluorescent dye via α-hemolysin (αHL). Fluorescent dye permeation into hybrid vesicles formed with 50 mol% LCP or 50 mol% SCP and 50 mol% POPC was observed with addition of αHL. Membrane permeability was assessed at 0 and 1 h. Scale bar: 20 µm. Graphs show intensity line profiles from 0 h (black line graph from blue dashed line in the image) and 1 h (orange line graph from red dashed line in the image).

In summary, we induced dewetting of the hybrid vesicles by controlling the oil phase composition or changing the polymer type. Based on these, we hypothesize that the thin membrane regions of partially dewetted vesicles will allow insertion of functional biopores, while the oil pocket might act as a reservoir of excess lipids and polymers to help maintain overall stability of the vesicle structure.

### Functionalization of nanopore protein on the dewetting hybrid vesicles

To verify that the thin hybrid membrane can host biopores, we examined whether αHL can transport small molecules into the hybrid vesicles. Hybrid vesicles composed of 50 mol% LCP and 50 mol% POPC were used to analyze dye permeation with or without the external addition of αHL **(Fig. 3F)**. When αHL was supplied, the dye permeated into the vesicles, and the interior and exterior fluorescence intensities almost reached equilibrium within 1 h (**Fig. S10**), as was previously observed for 100% lipid vesicles **(Fig. 2E)**. In contrast, no permeation was observed even after 1 h when αHL was not supplied **(Fig. S11)**. The same examination was performed with 50 mol% SCP and 50 mol% POPC. Again, the dye permeation was equally observed when αHL was supplied within 1 h **(Fig. 3F and Fig. S10)**. These results strongly suggest that dewetted hybrid vesicles contain localized bilayer regions that allow nanopores to insert and function.

### Stability and durability of hybrid vesicles

Hybrid vesicles incorporating polymers have been suggested to be more stable than those formed solely from phospholipids.^11, 19, 26^ Efforts are currently underway to exploit these advantages, and such vesicles are particularly promising for diagnostic technologies that use biological samples. However, vesicle stability in the presence of serum, a common component of samples used to diagnose infectious diseases, remains unknown, although hybrid membranes have shown enhanced serum stability for nanopore sensing,^18^ which suggests promise for vesicle applications too. Sufficient data demonstrating vesicle stability under practical conditions have yet to be obtained. We, therefore, evaluated the stability in serum of hybrid vesicles formed from a 20:80 squalene:octanol mixture, a composition that induces partial dewetting of the oil phase. When 100 mol% lipid vesicles were incubated in the presence of bovine serum for 1 h, the number of vesicles decreased significantly; a 70% reduction was observed at a serum concentration of 5 vol%, and a 90% reduction at 10 vol%. In contrast, for hybrid vesicles containing 50 mol% SCP or LCP, the reduction was less than 10% at a 5 vol% serum concentration and limited to 40% at a 10 vol% serum concentration **(Fig. 4A and Fig. S12)**. The likely reason for the loss of lipid vesicles is that protein components present in the serum, such as phospholipases, lipoproteins and the membrane attack complex of the complement system, are involved in interacting with the lipid vesicle membranes and destabilizing them. In contrast, hybrid vesicles remained much more resilient in serum. This is likely because the hydrophilic PEO (polyethylene oxide) segments inhibit serum protein adsorption, while the hydrophobic PBd (polybutadiene) segments enhance the mechanical stability of the membrane through polymer entanglement and enhanced membrane elasticity.

**Figure 4.**
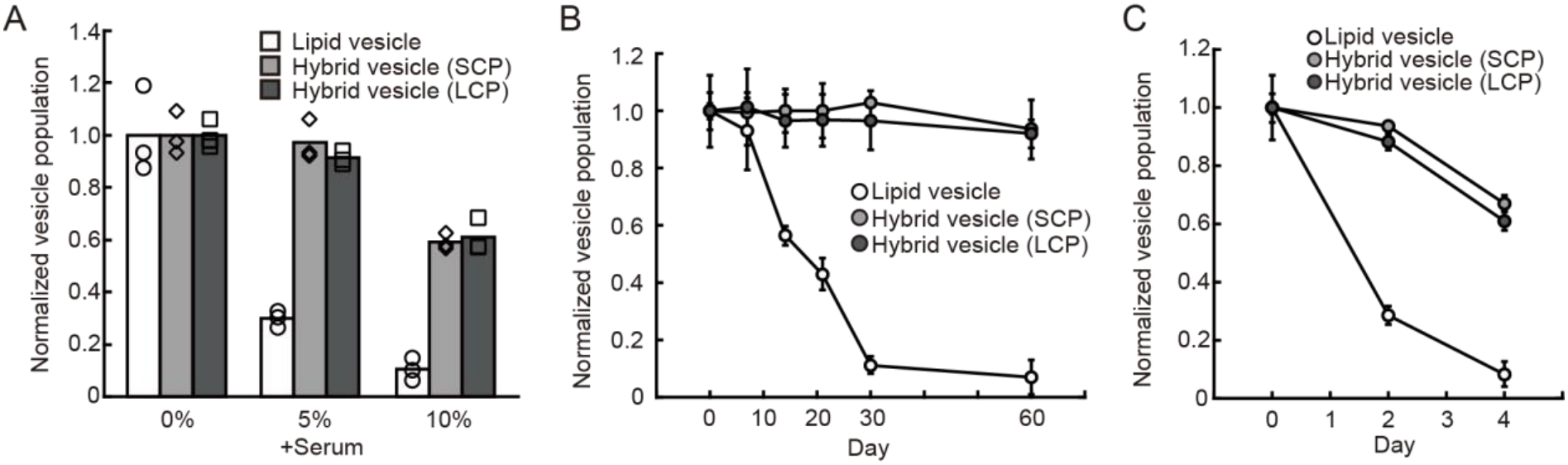
Stability of hybrid vesicles. **(A)** Lipid vesicles and hybrid vesicles containing 50 mol% SCP or LCP were mixed with 0%, 5%, or 10% bovine serum and incubated at 23 °C for 1 h. The number of remaining cells was counted to calculate the survival rate. **(B)** Lipid and hybrid vesicles prepared as in **(A)**, were stored at 4 °C for one month, and their survival rate was determined by counting the remaining cells. Data are presented as the mean ± SD of three independent experiments. **(C)** Lipid and hybrid vesicles were incubated at 37 °C for up to 4 days, and their survival rate was determined by counting the remaining cells as in **(B)**.

Furthermore, when examining long-term durability during low-temperature (4 ℃) storage without serum, lipid vesicles had almost completely disintegrated after 30 days, whereas the number of hybrid vesicles containing either SCP or LCP remained constant **(Fig. 4B)**. Furthermore, hybrid vesicle stability is also significantly enhanced compared to that of lipid vesicles at 37 ℃; more than 50% of the hybrid vesicles remained even after 4 days of incubation **(Fig. 4C)**. These results strongly support that hybrid vesicles containing polymer have high stability and durability compared to lipid vesicles and, therefore, demonstrates their potential for use as a biosensor capable of withstanding long-term storage.

### Construction of hybrid artificial cells that sense external signal

After successfully forming hybrid vesicles and inducing subsequent dewetting, we next performed a complex biochemical reaction within them. Protein synthesis is a core function for sustaining cellular life, consisting of a sequential biological reaction: transcription and translation. The transcription and translation machinery of *Escherichia coli* has been reconstituted from more than 30 kinds of purified protein components, including translation factors, and is known as the PURE system.^27^ We introduced the PURE system reaction mixture and DNA encoding green fluorescent protein (GFP) into the inner solution phase of the U-devise to form hybrid vesicles. We carried out transcription and translation within the vesicle to synthesize proteins (**Fig. 5AI**). The result shows that GFP was successfully synthesized in the hybrid vesicles containing 50 mol% SCP, as it was in lipid vesicles (**Fig. 5AII**). Surprisingly, the mean GFP fluorescence intensity of hybrid vesicles was approximately twofold higher than that of lipid vesicles (*p*<0.001; **Fig. 5AIII**). Although the exact cause remains unclear, possible mechanisms include reduced leakage of low-molecular-weight compounds (e.g., ATP) across the hybrid membrane compared with the LV membrane, or reduced adsorption of PURE components, such as nucleic acids,^28^ onto the hybrid membrane due to steric stabilisation by the PEO polymer.

**Figure 5.**
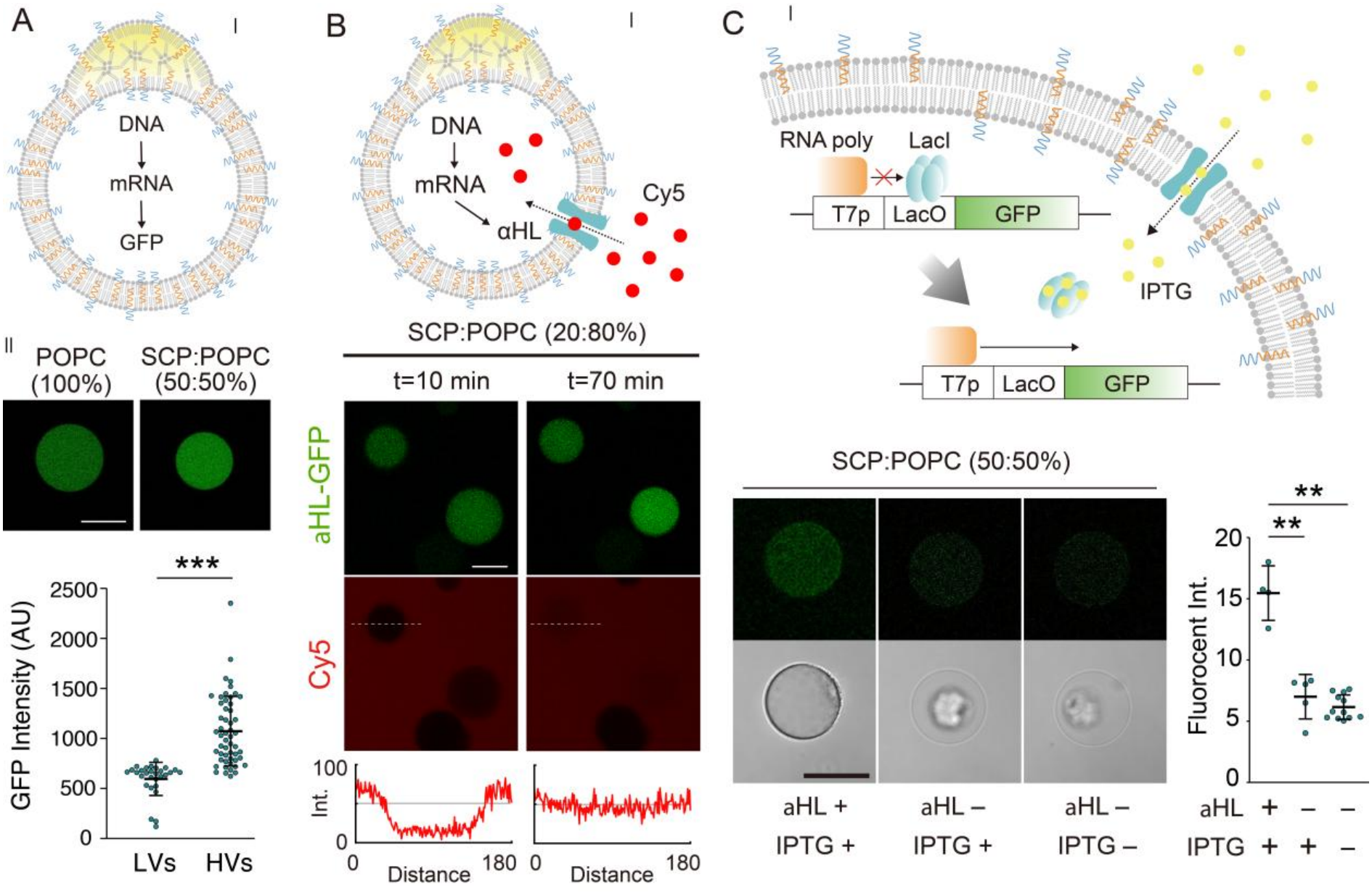
Gene expression within hybrid vesicles. **(A)** Expression of GFP. **(I)** Schematic of an artificial cell encapsulating a cell-free system inside a hybrid vesicle. Dewetted hybrid vesicles containing the PURE system carry out transcription and translation. **(II)** Green fluorescent protein (GFP) synthesis within lipid or hybrid vesicles. Hybrid vesicles were formed with 50 mol% SCP. **(III)** Statistical analysis of GFP fluorescent intensities in lipid and hybrid vesicles. **(B)** Expression of αHL. **(I)** Schematic of an artificial cell synthesizing α-hemolysin (αHL) inside a hybrid vesicle. The synthesized αHL localizes to the thin hybrid bilayer formed by dewetting, allowing influx of Cy5 dye. **(II)** Synthesis of an αHL-GFP fusion protein in hybrid vesicles consisting of 20 mol% SCP and 80 mol% POPC. Cy5 influx was observed at 10 and 70 min. Fluorescent intensities of Cy5 along the white dashed lines are shown below the images. **(C)** Gene circuit utilising LacO. **(I)** Schematic of IPTG-inducible gene expression within hybrid vesicles. The template DNA contains the LacO sequences upstream of the GFP gene. LacI binds to LacO to repress transcription, and the repression is relieved when IPTG, transported from the exterior via αHL, binds to LacI. **(II)** IPTG-induced GFP synthesis. Hybrid vesicles consisting of 50 mol% SCP and 50 mol% POPC were treated externally with IPTG and αHLR20, an enhanced αHL variant. Controls omitted either αHLR20 or both αHL and IPTG. Scale bar: 20 µm. **(III)** Statistical analysis of fluorescent intensities of the induced GFP synthesis. \*\*\**p*<0.001; \*\**p*<0.01.

Next, we tried to synthesize αHL inside hybrid vesicles. Since αHL works on a vesicle membrane, it might be possible to observe its transport activity if the hybrid membrane has undergone dewetting to form a thin membrane (**Fig. 5BI**). When hybrid vesicles containing the PURE system and DNA coding αHL were formed with 20 mol% SCP, we observed that Cy5 dye transported into the inside of hybrid vesicles within 70 minutes incubation after adding Cy5 (**Fig. 5BII**). The difference of Cy5 intensities before (t=10 min) and after (t=70 min) incubation was clearly shown, suggesting αHL synthesized in the vesicle localized onto the thin hybrid membrane and transported Cy5 dye from the outside to inside the vesicle lumen.

Finally, we performed gene expression in response to an external signal within hybrid vesicles. After hybrid vesicle formation, we supplied purified αHL externally to form pores in the thin hybrid membrane regions. Inside the vesicles, we encapsulated GFP DNA with LacO sequences upstream of the gene, along with purified LacI proteins. Under this condition, LacI binds to the LacO sequence and represses downstream transcription (the off state). When the inducer isopropyl-β-D-thiogalactopyranoside (IPTG) is transported into the vesicles from the outside, it binds to LacI and relieves the repression, resulting in GFP synthesis (**Fig. 5CI**). However, when both αHL and IPTG were added, no GFP synthesis was observed within the vesicles. We observed the induction of GFP synthesis by IPTG in an *in vitro* experiment using the same component concentrations. This indicates that the supplied αHL did not function efficiently on the hybrid vesicles, and thus sufficient IPTG could not enter the vesicles.

To overcome this problem, we switched to an enhanced αHL variant (αHLR20), which was developed by in vitro evolution by Fujii *et al*.^29^ αHLR20 is a mutant with a 30-fold higher pore-formation efficiency than the wild type. As expected, when αHLR20 was added with IPTG, GFP expression was observed within the hybrid vesicles (**Fig. 5CII**). In contrast, we observed no significant expression when αHLR20 or αHLR20 and IPTG were omitted. The weak GFP fluorescence in these controls likely reflects leaky expression due to equilibrium between LacI binding to and dissociating from the LacO sequences. We further confirmed the significance of IPTG-induced GFP synthesis by measuring vesicle fluorescence intensities, which were approximately three times higher in induced vesicles than in the control (**Fig. 5CIII**). These results support that hybrid vesicles host αHL on the dewetted membrane regions and allow IPTG influx, which unlocks gene expression inside.

## Discussion

Here, we have demonstrated the formation of artificial cells with a hybrid lipid-polymer membrane. By systematically varying oil-phase composition, we developed a refined protocol for microfluidic assembly of hybrid vesicles that enables membrane dewetting and the formation of thin vesicle bilayer regions. We selected an 80:20 octanol:squalene mixture as a practical balance between dewetting efficiency and vesicle yield. While complete dewetting of the oil droplet from the vesicle is not commonly observed, the vesicles are all partially dewet, giving a large surface area of thin bilayer membrane that can be functionalized and the vesicle yield was considerably higher than for 100% octanol, where complete dewetting and separation of the oil droplet were more prevalent. Despite this, the small oil reservoir localized within the partially dewet membranes of these hybrid vesicles may be beneficial to the overall stability by providing a reservoir of excess lipid and polymer to aid membrane repair and integrity. This is analogous to mechanisms in living cells where excess plasma membrane area is stored in membrane folds and invaginations to buffer against environmental stresses^30^ and lipid droplets are dynamic organelles that store and release lipids dependent upon cellular demand.^31^

The value of hybrid vesicles compared to more traditional lipid-based artificial cells is found in their enhanced durability and stability. In this work, this is evident in their exceptional stability under cold storage at 4 ℃ and their superior resilience in serum compared with a purely lipid-based alternative. This improved toughness and longevity are critical to the potential of artificial cells to be viable within real-world applications. Here, the improved stability in serum could open up potential applications in diagnostic sensing of blood samples, for example.

However, the enhanced durability of hybrid vesicles would be immaterial if these systems cannot also provide comparable biofunctionality to their lipid counterparts. While standardisation of parts has not yet been developed for artificial cell engineering,^2^ as it has for top-down engineering of living cells,^32^ there are several common tools used widely within the artificial cell community. These widespread components include cell-free transcription-translation (TX-TL) using the PURE system and membrane transport via α-hemolysin pores.^33^ Here, we show that both tools function in hybrid vesicles and can be combined to demonstrate a functional gene circuit utilising the Lac operon, a Lac inhibitor and IPTG for regulatory control. Furthermore, the TX-TL of GFP is significantly enhanced in hybrid vesicles compared to the lipid-only control. This may be due to another feature of hybrid vesicles, which is their reduced permeability compared to lipid membrane vesicles.^11, 17, 34^ This may improve retention of small-molecule cofactors, ions, metabolites and substrates critical to the optimal function of PURE.

In conclusion, we have demonstrated methods for successfully fabricating highly durable artificial cells based on hybrid lipid-polymer membranes, which can be equipped with transmembrane channels and encapsulate complex biochemical functionality. Strategies to improve the stability and toughness of artificial cells are critical for moving beyond fundamental research to construct and understand biology and to translate these highly functional materials into technology applications that address societal challenges and needs. Here, we have demonstrated a basic application in biosensing. We propose that future work should emphasise the characterisation and enhancement of artificial cell stability when investigating proof-of-principle applications of these systems projected to have potential for real-world use.

## Materials and methods

### Materials

1-palmitoyl-2-{6-[(7-nitro-2-1,3-benzoxadiazol-4-yl)amino]hexanoyl}-*sn*-glycero-3-phosphoethanolamine (NBD PE), 1-palmitoyl-2-oleoyl-glycero-3-phosphocholine (POPC), and 1,2-dioleoyl-sn-glycero-3-phosphoethanolamine-N-(lissamine rhodamine B sulfonyl) (ammonium salt) (Liss Rhod PE) were purchased from Avanti Polar Lipids (AL USA). Diblock copolymers poly(butadiene-b-ethylene oxide) (0.65-*b*-0.50 and 1.2-*b*-0.7) and rhodamine B–terminated poly(1,2butadiene)-b-poly(ethylene oxide) (1.2–*b*–0.6) were purchased from Polymer Source Inc. (Montreal, Canada). Pluronic F-68 polyol, 10% solution (100X) was purchased from MP Biomedical (USA). Chloroform was purchased from VWR International Ltd. (Lutterworth, UK). α-Hemolysin from Staphylococcus aureus, sulfo-cyanine 5 (Cy5), fetal bovine serum, 1-octanol, squalene, mineral oil, calcein, glucose, and sucrose were purchased from Sigma-Aldrich. Dextran, Rhodamine B (10,000 MW) was procured from Invitrogen by Thermo Fisher Scientific. Toluene was purchased from Fisher Scientific Ltd. DOW SYLGARD 184 silicone elastomer was purchase from Farnell, UK. PUREfrex 2.0 was purchased from GeneFrontier (Japan). Ibidi dishes (µ-Dish 35 mm) were purchased from Thistle Scientific LTD (UK). Filtered MilliQ water (filtered and deionized water 18.2 MΩ cm at 25 °C) was used for buffer and sample preparation.

### Microfluidic device fabrication

The microfluidic device (U-device) used in this study was based on the design previously reported.^23, 35^ The PDMS channel (the actual design is depicted as Fig. S4 in the Supporting Information) was fabricated using the standard one-step replica-molding process. In practice, the master was fabricated by micropatterning SU-8 resin (SU-8 3025, KAYAKU Advanced Materials, Inc., Japan) on a 2-inch silicon wafer (Matsuzaki Seisakusyo Co., Ltd., Japan) with a height of 22.5 µm according to the manufacturer’s protocol. The microchannel was obtained by moulding PDMS (Sylgard-184, Dow Corning) from this master. After opening the inlet and outlet holes by using a biopsy punch (φ = 1 mm), we bonded the device to a glass slide, on which a thin PDMS layer was spin-coated, after O_2_ plasma treatment (O_2_ flow rate 20 ml/min, 75 W for 5 s) by using a reactive ion etching (RIE) apparatus (FA-1, Samco Inc., Japan). The device was used immediately after inserting the Teflon tubes (1 mm OD and 0.5 mm ID) without further processing.

### Preparation of solutions

#### Lipid/polymer in oil

Lipid/polymer in oil solutions for GUV fabrication using the inverted-emulsion and microfluidic methods were prepared from 50 mM chloroform stock solutions of POPC and polybutadiene-block-poly(ethylene oxide) (PBd-*b*-PEO; 0.65-b-0.50 and 1.2-b-0.7). Briefly, appropriate volumes of the stock solutions were combined in clean glass vials, and the chloroform was evaporated under a stream of nitrogen gas to form thin films of the lipid/polymer mixtures. The resulting films were dried under vacuum overnight to remove residual chloroform. The desired oil or oil mixture (octanol, squalene, toluene, or mineral oil) was then added to each vial under a stream of nitrogen gas to minimise exposure to atmospheric moisture. The mixtures were heated to 60 °C and vortexed to facilitate solubilisation. The final total concentration of POPC and PBd-*b*-PEO in the oil phase was adjusted to 5–15 mM, depending on the amount of oil added and the GUV fabrication method employed.

#### Inner and outer aqueous solution

The inner and outer aqueous solutions were prepared using Milli-Q water. The inner aqueous solution contained sucrose (300 or 600 mM) and 10 µM of the desired fluorescent probe, either calcein or rhodamine B-labelled dextran (RhB-dextran; molecular weight 10 kDa) while the outer aqueous solution contained corresponding concentration of glucose. The osmolarity of both the inner and outer aqueous solutions was measured experimentally using a Gonotec® Osmomat® 3000 osmometer to ensure iso-osmotic conditions across the vesicle membrane. For GUVs prepared using the microfluidic method, the outer solution also contained 1 wt% Pluronic F-68. Notably, F-68 was not included in the outer aqueous solution for GUVs prepared using the inverted-emulsion method.

### Preparation of lipid-polymer hybrid GUVs

#### Inverted emulsion method

Briefly, 500 µL of glucose solution (300 mM) was added to a 1.5 mL microcentrifuge tube, followed by the careful addition of 100 µL of the lipid–polymer oil solution to form an oil layer above the aqueous phase. The final total concentration of POPC and PBd-*b*-PEO in the oil phase was 5 mM. The system was left undisturbed for 10–15 min to allow the formation of a lipid–polymer monolayer at the oil–water interface. Simultaneously, 250 µL of the same lipid–polymer oil solution was transferred to a separate 1.5 mL microcentrifuge tube. Subsequently, 20 µL of the inner aqueous solution was added, and the mixture was vortexed for 30 s to generate a water-in-oil emulsion. The resulting emulsion was carefully layered onto the preformed oil–water interface. The sample was immediately centrifuged at 660 × g for 10 min to facilitate the transfer of the emulsion droplets across the interface and the formation of GUVs. The resulting vesicles were collected from the bottom of the tube and resuspended in fresh outer aqueous solution. The vesicles were stored at 4 °C until further use.

#### Microfluidic method

Lipid–polymer hybrid W/O/W droplets were fabricated using a U-shaped microfluidic device (U-device) connected to a nitrogen-driven pressure-control system (MFCS-EZ, Fluigent). Vesicle formation was monitored using an inverted optical microscope (IX73, Olympus) equipped with a 10× objective (NA 0.30, Olympus), an sCMOS camera (Zyla, Andor, Oxford Instruments), and a halogen illumination system controlled by a lamp power supply (TH4-100R, Olympus). Images were acquired using MetaMorph imaging software (Molecular Devices, version 7.8.6.0).

The inner aqueous phase consisted of sucrose solution (600 mM), while the outer aqueous phase consisted of glucose solution (600 mM) along with 1 wt% Pluronic F-68. The oil phase consisted of an octanol–squalene mixture containing a final total concentration of 9.2 mM POPC and PBd-*b*-PEO (1.2-b-0.7). The octanol-to-squalene composition was systematically varied, with octanol-squalene volume fractions varying from 100% to 0%.

GUVs were generated at room temperature by independently controlling the pressures applied to the inner aqueous, oil, and outer aqueous phases using the nitrogen-driven pressure-control system operated through Fluigent OxyGEN software (version [2.0.0.0]). The inner aqueous, oil, and outer aqueous phases were loaded into separate reservoirs and introduced into their respective microfluidic channels through Bohlender® PTFE tubing (0.5 mm inner diameter, 1.0 mm outer diameter, and 0.25 mm wall thickness). The flow of each phase was independently regulated by adjusting the applied pressure. The pressures applied to the inner aqueous, oil, and outer aqueous phases were 30 ± 2 kPa, respectively. The resulting GUVs were collected from the outlet of the microfluidic device into an Eppendorf and were stored at 4 °C until further use.

A similar microfluidic procedure was used to prepare short-chain polymer hybrid vesicles (SCP HVs) using PBd-*b*-PEO (0.65-*b*-0.50) at a total POPC and polymer concentration of 15.2 mM in the oil phase. The resulting vesicles were stored at 4 °C until further use.

### Surface passivation

To minimise GUV adhesion to the glass surface and prevent vesicle rupture during imaging, Ibidi (µ-Dish 35 mm) imaging dishes and glass coverslips were passivated with bovine serum albumin (BSA). Briefly, 50–150 µL of an aqueous BSA solution (25 mg mL⁻¹) was added to the surface of each dish or coverslip and kept undisturbed for 3–5 min. The surfaces were then washed several times with Milli-Q water to remove excess BSA and dried under a stream of nitrogen gas before use.

### Analysis of lipid-polymer membrane composition

The membrane composition of lipid–polymer HVs was evaluated by incorporating 0.1 mol% RhB-terminated PBd-*b*-PEO and NBD-PE as fluorescent labels for the polymer and lipid components, respectively. Fluorescence intensity profiles of NBD-labelled LVs, RhB-labelled PVs, and dual-labelled HVs were analysed using ImageJ to assess the co-localisation of lipid and polymer components within the hybrid membranes.

### Analysis of storage stability and serum stability of hybrid GUVs

To evaluate long-term storage stability, giant unilamellar vesicle (GUV) populations were monitored during refrigerated storage at 4 °C. Briefly, 20 µL aliquots of vesicle suspensions were loaded into BSA-passivated Ibidi imaging dishes and imaged with a confocal microscope utilizing a 10× objective. Representative field regions were acquired through tile-scanning on days 0, 7, 14, 21, and 30. Captured images were subsequently processed using ImageJ (Fiji) software to quantify variations in vesicle density over time.

### Evaluation of α-HL mediated pore formation in hybrid GUVs

The formation of functional membrane pores by α-hemolysin (αHL) in lipid–polymer HVs was evaluated by monitoring the internalisation of sulfo-Cyanine5 (Cy5). Briefly, αHL and Cy5 were added to the HV suspension at final concentrations of 300 nM and 10 µM, respectively. The experiment was conducted at room temperature for 60 min, with fluorescence images acquired at 10 min intervals, beginning immediately after the addition of αHL and Cy5 at 0 min. The time-dependent accumulation of Cy5 fluorescence within the vesicle lumen was monitored by fluorescence microscopy to assess αHL-mediated membrane pore formation.

### Preparation of template DNAs for cell-free protein synthesis

The template DNAs used for the cell-free protein synthesis were prepared by PCR. The PCR template DNA and primer set combinations are summarized in **Table S2**. In general, the stock concentration of template DNA was adjusted to 50 nM.

### Cell-free protein synthesis in artificial cells

Cell-free gene expression was performed using PUREfrex 2.0 (GeneFrontier, Japan) according to the manufacturer’s instructions. Template DNA encoding superfolder green fluorescent protein (sfGFP) was added to the reaction mixture. The reaction mixture was then supplemented with glucose to prepare an inner solution containing 600 mM glucose and the cell-free expression components. The obtained artificial cells were then incubated at 37 °C for 1-2 h using a heating block (MD-MINI, Major Science) before further analysis.

### Artificial cell molecular sensing

To construct artificial cells for molecular sensing, an inner solution containing PUREfrex 2.0 (GeneFrontier, Japan), a DNA template encoding LacI-regulated sfGFP (**Table S3**), 200 nM LacI, and 600 mM glucose was prepared. An outer solution containing Solution I of PUREfrex 2.0, 1% (v/v) Pluronic F-68, and 600 mM sucrose was also prepared. Following artificial cell formation, αHL and isopropyl β-D-1-thiogalactopyranoside (IPTG) were added to the artificial cell suspension at final concentrations of 400 nM and 10 mM, respectively. The samples were subsequently incubated at 37 °C for 3 h and imaged using a Nikon ECLIPSE Ti2 inverted microscope equipped with 10×, 20×, and 60× objective lenses. The acquired images were analysed using ImageJ software to quantify GFP fluorescence intensity within the artificial cells.

## Acknowledgements

We thank Prof. Tomoaki Matsuura and Xu Han for kindly providing αHL (R20).

The work was supported by ASPIRE Program (26jf0126009h0003 to Y.K.) from Japan Agency for Medical Research and Development (AMED) and the Medical Research Council (MRC, UK) and the International Science Partnerships Fund (ISPF) (UKRI291 to P.B.). JSPS Kakenhi; 24H02287 and 24K02000 for Y.K.; 24K01320 and 24H01155 for H.S.,

## Author contributions

P.A.B., S.D.E., S.P.M. and Y.K. conceived the study, designed the work, and interpreted the data. Y.S., S.S. and C.M. performed most experiments and data analyses. S.N. and H.S. designed the microfluidics device. P.A.B. and Y.K. wrote the manuscript. All authors read and revised the manuscript.

