## Supplementary Information for "Polymer-Lipid Hybrid Artificial Cells with Enhanced Durability for Biosensing"

* Corresponding authors: ykuruma@jamstec.go.jp, P.A.Beales@leeds.ac.uk



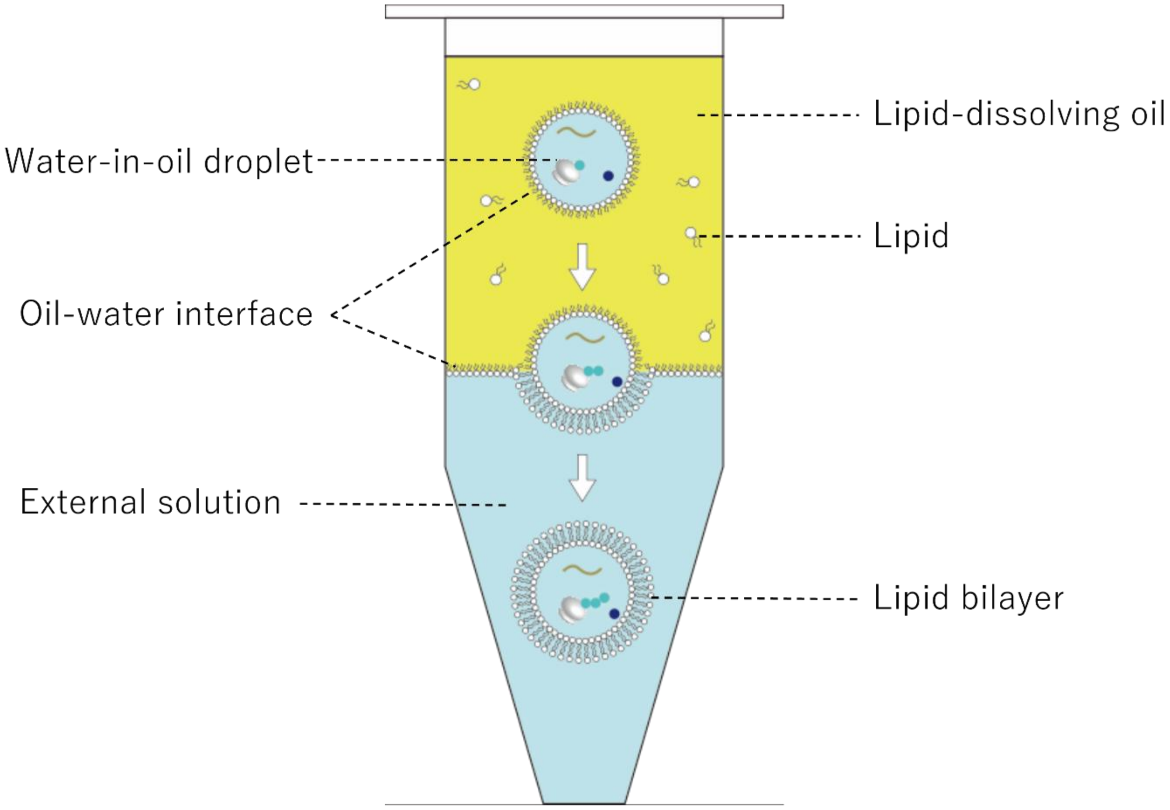


**Fig. S1** Schematic representation of GUV fabrication using emulsion-transfer method. Water-in-oil droplets, prepared by mixing an aqueous solution with a lipid-dissolving oil, are layered onto an external solution of matched osmolarity. Subsequent centrifugation drives the droplets through the oil–water interface, where they acquire a second lipid leaflet to form GUVs (artificial cells) bounded by a lipid bilayer in the external solution.

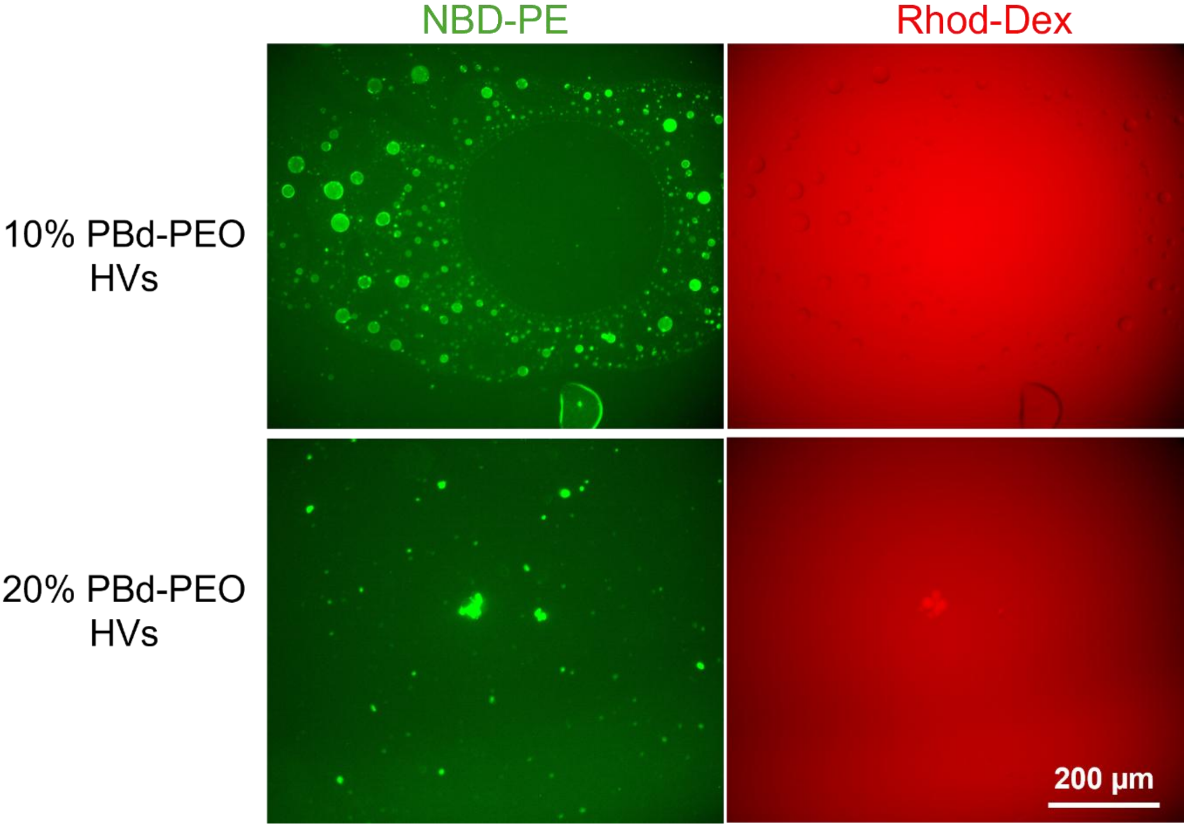


**Fig. S2** Confocal Images showing lack of any lipid-polymer hybrid vesicle formation upon adding 10 and 20 mol% PBd-PEO to 90 and 80 mol% POPC, respectively during emulsion-transfer method. NBD-PE was used as fluorescent bilayer marker while RhB-Dextran as an encapsulant.

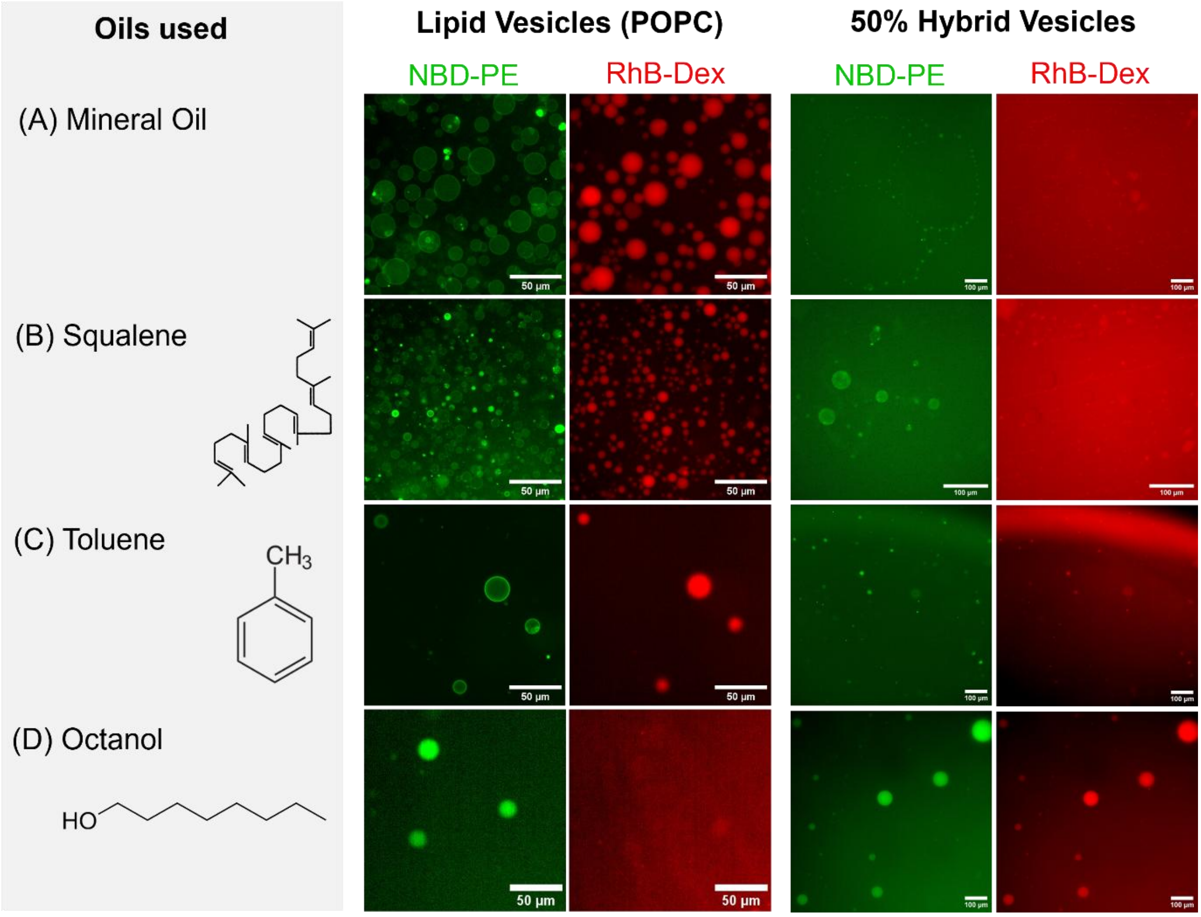


**Fig. S3** Confocal images of POPC vesicles and 50-50 mol% POPC-PBD-PEO hybrid vesicles using different (A) mineral oil, (B) squalene, (C) toluene, and (D) Octanol via emulsion-transfer method.

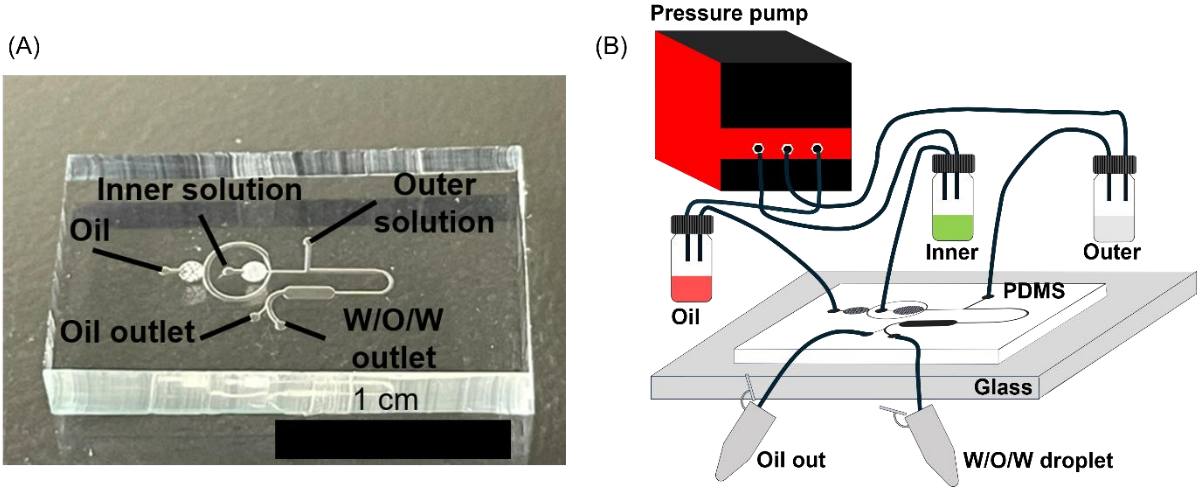


**Fig. S4** (A) PDMS microfluidic device showing the three inlets for lipid in oil, inner, and outer aqueous solution and two outlets for the collection of oil waste and W/O/W vesicle. (B) Schematic representation of the nitrogen-driven pressure-controlled microfluidic setup for the fabrication of GUVs.

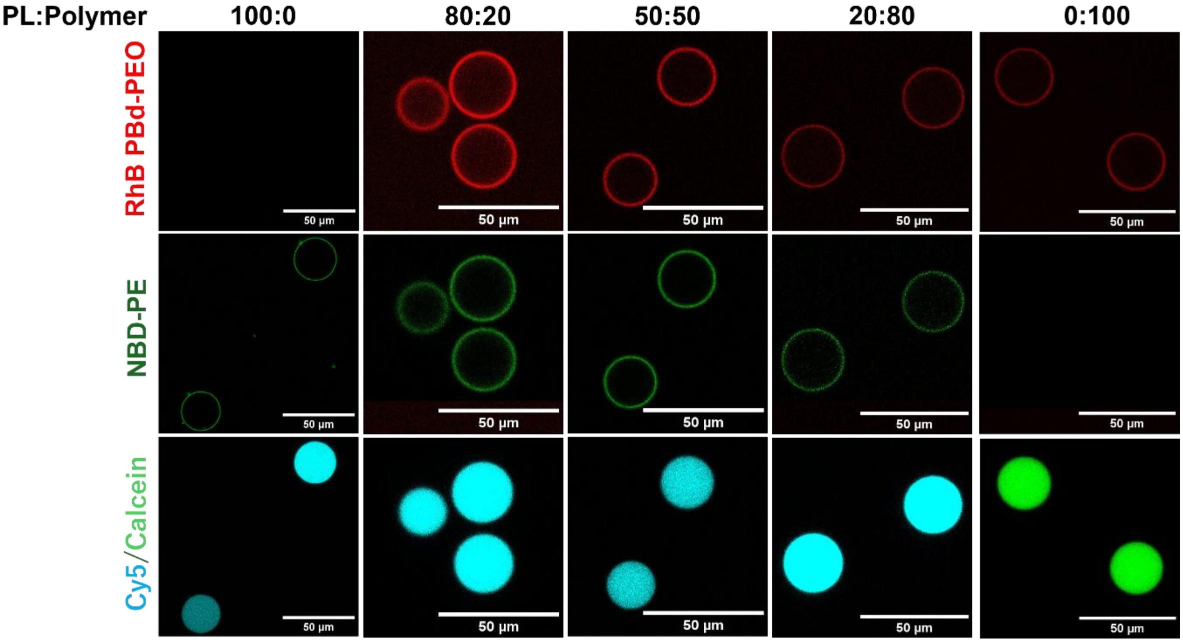


**Fig. S5** Confocal images of hybrid vesicles formed at various phospholipid (PL)-to-polymer ratios. NBD-PE and Cy5 were used to stain membrane and internal aqueous phase, respectively. NBD-PE/RhB PBd-PEO were used to stain membrane while calcein/Cy5 were used in internal aqueous phase.

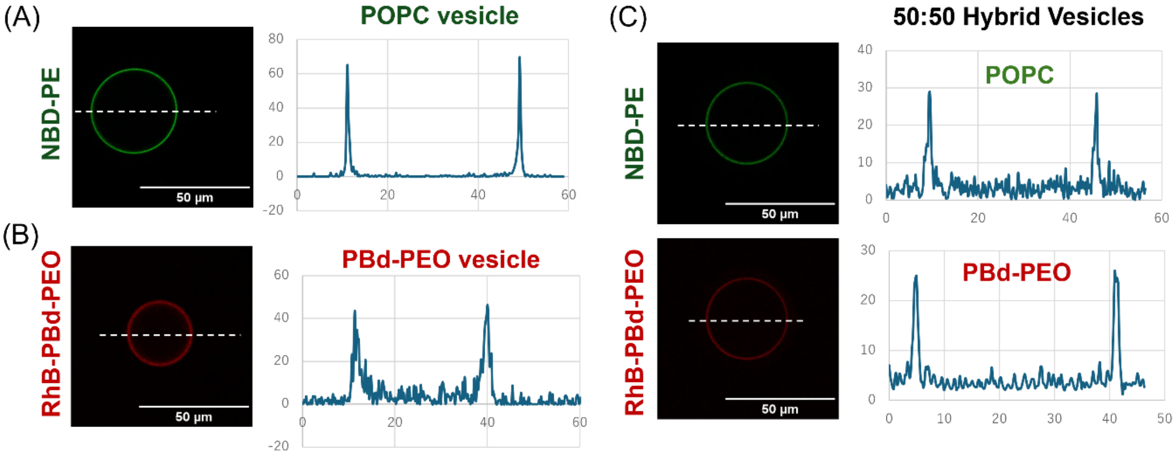


**Fig. S6** Confocal images of (A) NBD-PE (0.1 mol%) labelled POPC vesicle, (B) RhB PBd-PEO (0.1 mol%) labelled PBd-PEO vesicle, and (C) NBD-PE and RhB PBb-PEO (0.05 mol% each) labelled POPC-PBd-PEO hybrid vesicle along with their intensity profiles across the bilayer.

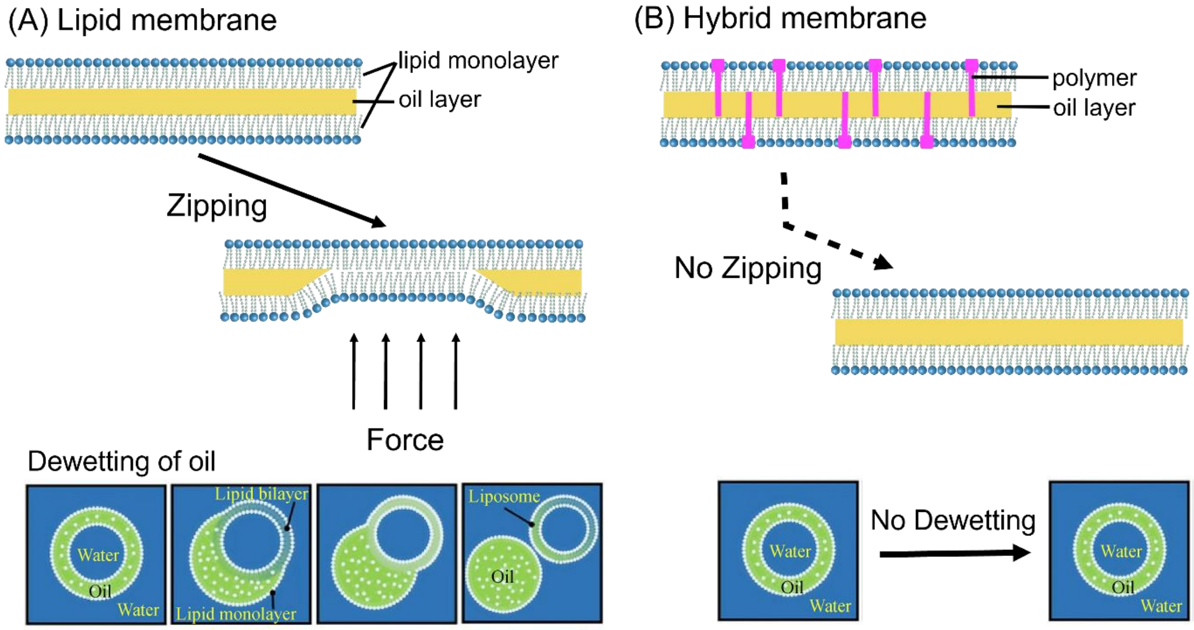


**Fig. S7** Schematic representation of zipping in case of (A) lipid membranes and (B) lipid-polymer hybrid membranes in GUVs highlighting lack of dewetting in case of hybrid membranes.

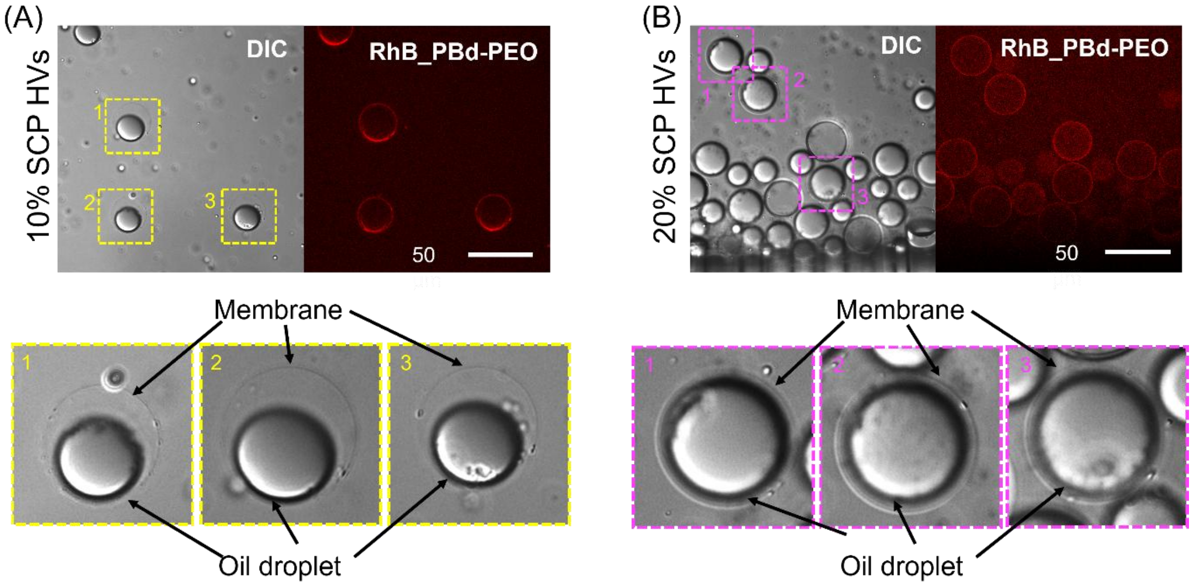


**Fig. S8** Confocal images (DIC and RhB channel) of (A) 10 mol% and (B) 20 mol% SCP HVs with corresponding POPC (90 and 80 mol%, respectively) using 80% squalene-20% octanol mixture.

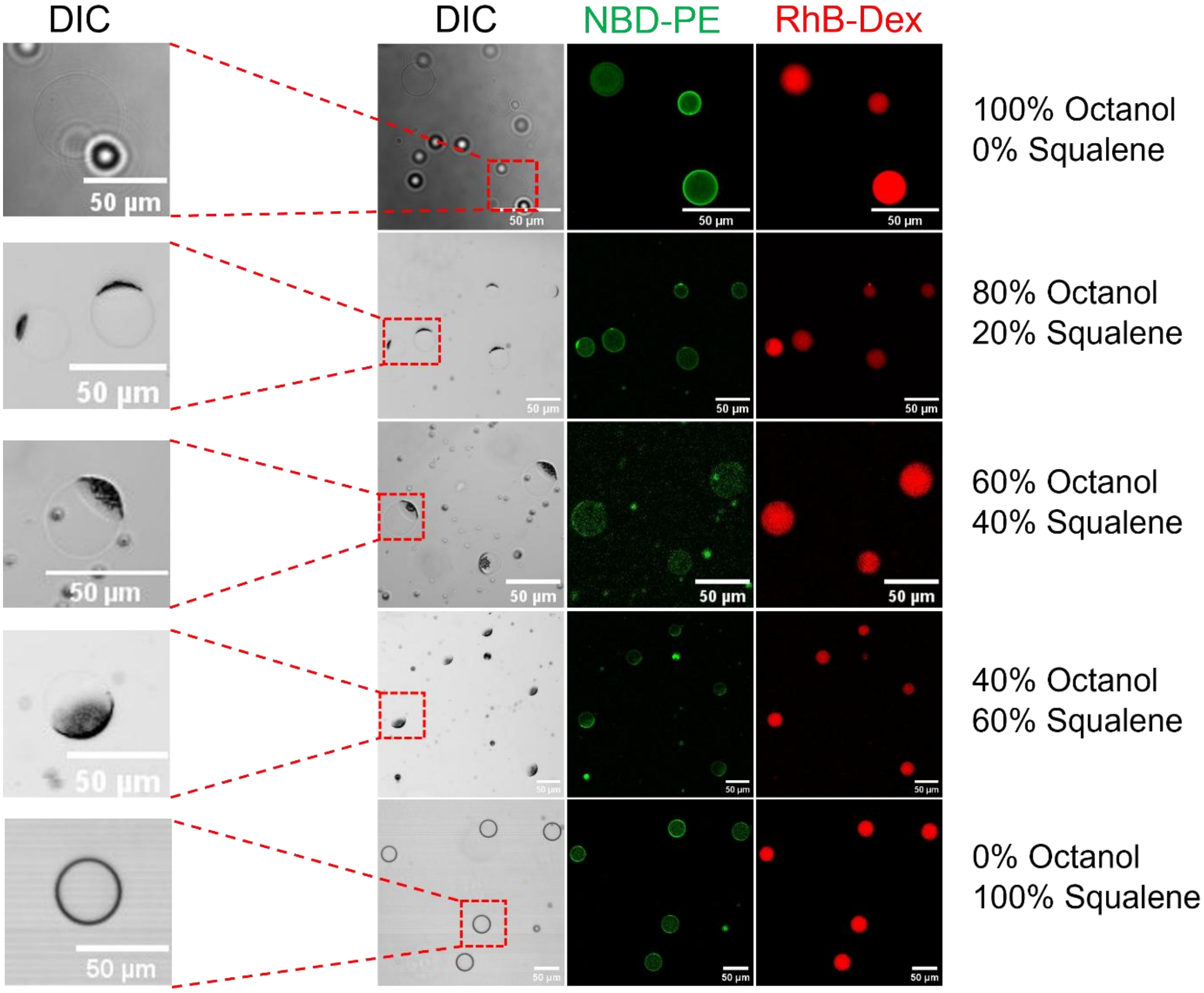


**Fig. S9** Confocal images of 50 mol% POPC-LCP HVs fabricated using different octanol-squalene oil mixture ranging from 100% octanol-0% octanol.

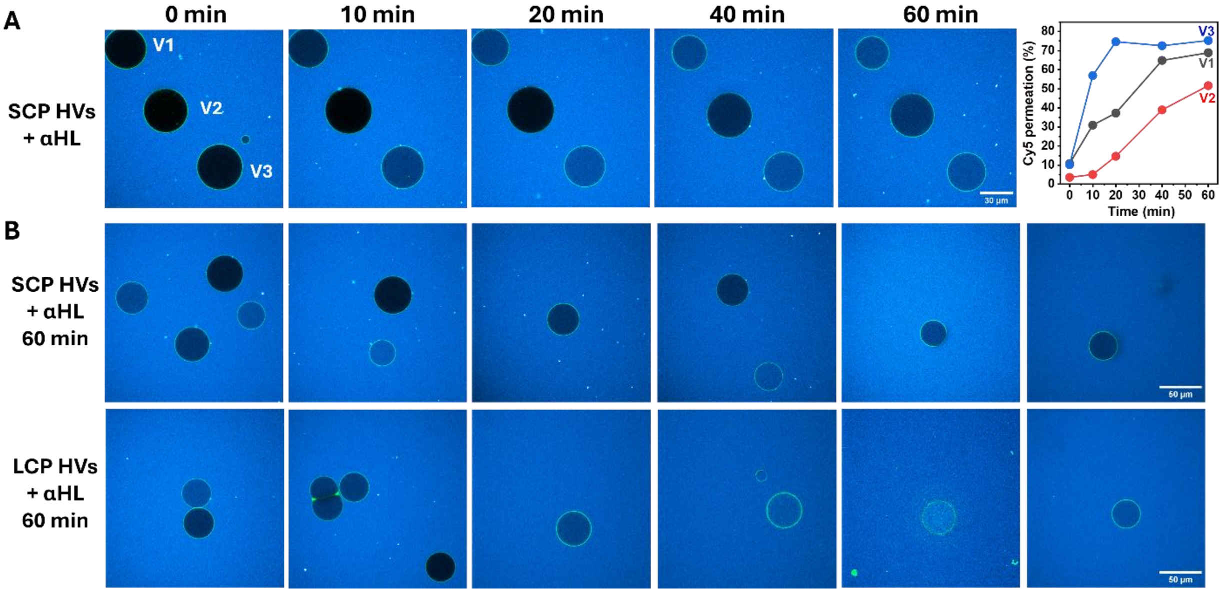



**Fig. S10** (A) Confocal images showing kinetics of Cy5 permeation in SCP HVs. (B) Confocal images of Cy5 permeation in HVs formed with 50 mol% LCP/SCP and 50 mol% POPC, observed after 60 min of addition of αHL and Cy5.

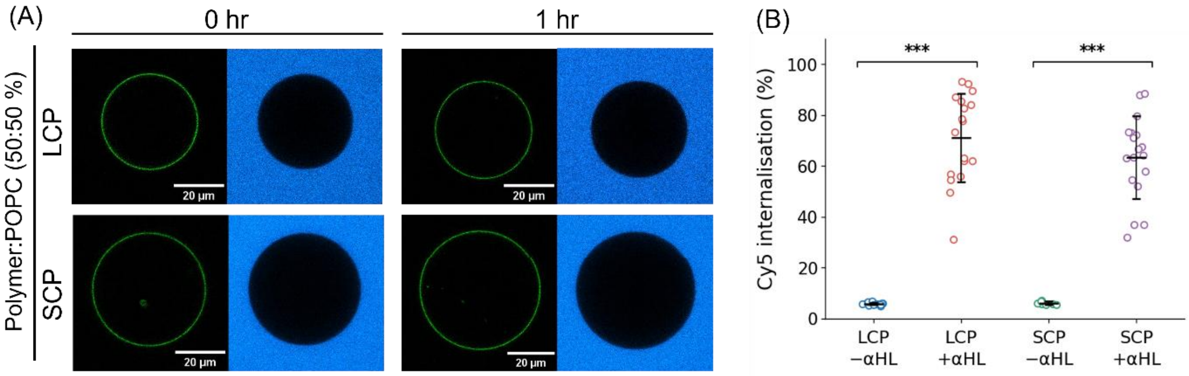


**Fig. S11** (A) Confocal images of Cy5 permeation into hybrid vesicles formed with 50 mol% LCP or 50 mol% SCP and 50 mol% POPC, observed without addition of αHL. (B) Statistical analysis of membrane permeation in 50 mol% LCP and SCP HVs via Cy5 (10 μm) internalisation with and without αHL. The Cy5 internalisation was observed for 60 min (*** indicates $p<0.001$).

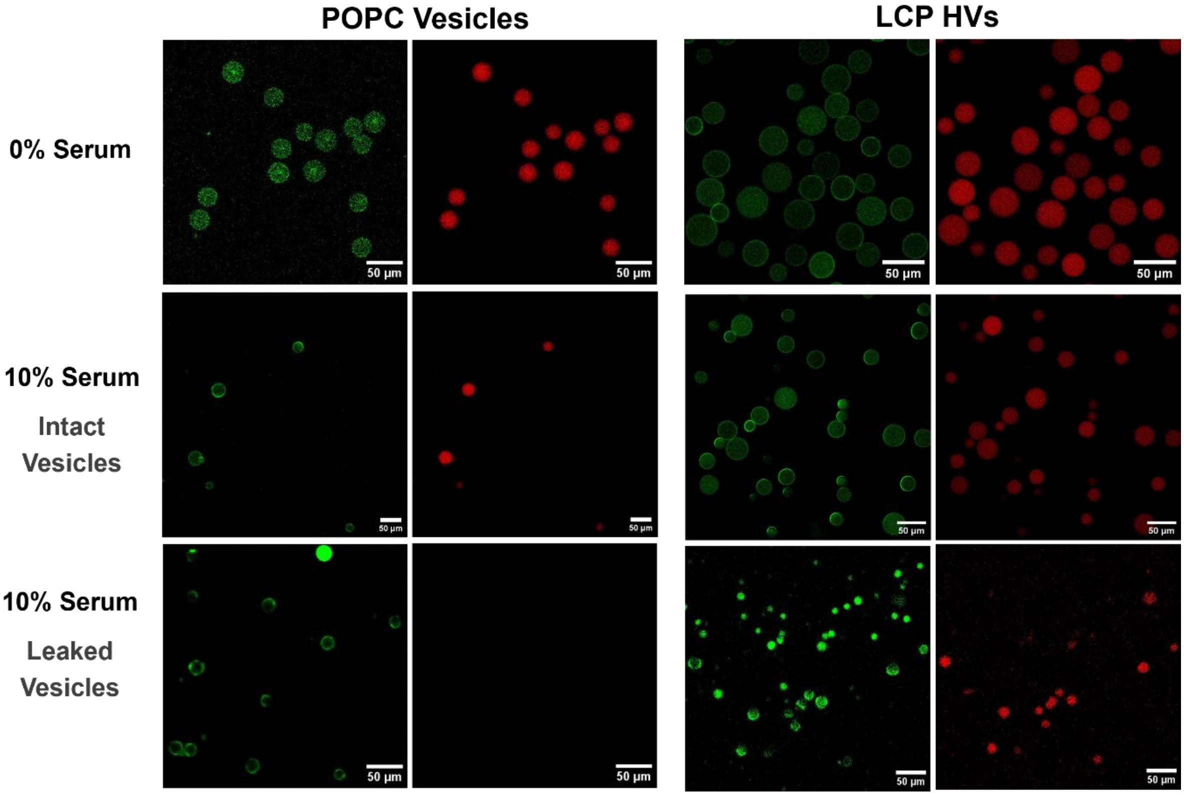


**Fig. S12** (A) Confocal images of POPC and LCP hybrid vesicles upon addition of 0 and 10% serum after 60 min. The leaked vesicles were observed at a different plane compared to the intact vesicles.

Table S1. Details of the PBd-*b*-PEO polymer used

| | Long Chain Polymer: PBd-*b*-PEO (1.2-b-0.7) | Short Chain Polymer: PBd-*b*-PEO (0.65-b-0.5) |
| --- | --- | --- |
| Mol. wt. of the PBd block | 1,200 g/mol | Approx. 650 g/mol |
| Mol. Wt. of the PEO block | 700 g/mol | Approx. 500 g/mol |
| Total mol. wt. | 1,900 g/mol | Approx. 1,150 g/mol |
| Approx. deg. of polymerization of PBd | 22 | Approx. 12 |
| Approx. deg. of polymerization of PEO | Approx. 16 | Approx. 11 |
| PBd wt. fraction | Approx. 63% | Approx. 57% |
| PEO wt. fraction | Approx. 37% | Approx. 43% |
| PBd/PEO wt. ratio | Approx. 1.71 | Approx. 1.30 |
| D =$M_w/M_n$ | Approx. 1.02 | Approx. 1.09 |
| Molecular-chain characteristics | Longer and more hydrophobic | Shorter and relatively more hydrophilic |
| General tendency in self-assembled membranes | Tends to form thicker, less fluid membranes | Tends to form thinner, more fluid membranes |

Table S2. Primer sequence used in the PCR experiments.

| | |
|---|---|
| T7 promoter primer | TAATACGACTCACTATAGGG |
| T7 terminator primer | ATGCTAGTTATTGCTCAGCGG |

Table S3. DNA sequence used in the expression experiments.

| |
|---|
| **1. pET32a-sfGFP**<br>TAATACGACTCACTATAGGGGAATTGTGAGCGGATAACAATTCCCCTCTAGAAATAATTT<br>TGTTTAACTTTAAGAAGGAGATATACATATGAGTAAAGGAGAAGAACTTTTCACTGGAG<br>TTGTCCCAATTCTTGTTGAATTAGATGGTGATGTTAATGGGCACAAATTTTCTGTCCGT<br>GGAGAGGGTGAAGGTGATGCAACAAACGGAAAACTTACCCTTAAATTTATTTGCACTA<br>CTGGAAAACTACCTGTTCCATGGCCAACACTTGTCACTACTTTAACTTATGGTGTTCAA<br>TGCTTTTCCCGTTATCCGGATCACATGAAACGGCATGACTTTTTCAAGAGTGCCATGC<br>CCGAAGGTTATGTACAGGAACGCACTATATCTTTCAAAGATGACGGGACCTACAAGAC<br>GCGTGCTGAAGTCAAGTTTGAAGGTGATACCCTTGTTAATCGTATCGAGTTAAAAGGTA<br>TTGATTTTAAAGAAGATGGAAACATTCTCGGACACAAACTCGAGTACAACTTTAACTCA<br>CACAATGTATACATCACGGCAGACAAACAAAAGAATGGAATCAAAGCTAACTTCAAAAT<br>TCGCCACAACGTTGAAGATGGATCCGTTCAACTAGCAGACCATTATCAACAAAATACTC<br>CAATTGGCGATGGCCCTGTCCTTTTACCAGACAACCATTACCTGTCGACACAATCTGT<br>CCTTTCGAAAGATCCCAACGAAAAGCGTGACCACATGGTCCTTCTTGAGTTTGTAACT<br>GCTGCTGGGATTACACATGGCATGGATGAGCTCTACAAATAA |
| **2. pET29b-αHL_ sfGFP**<br>TAATACGACTCACTATAGGGGAATTGTGAGCGGATAACAATTCCCCTCTAGAAATAATTT<br>TGTTTAACTTTAAGAAGGAGATATACATATGGCAGATTCTGATATTAATATTAAAACCGGT<br>ACTACAGATATTGGAAGCAATACTACAGTAAAAACAGGTGATTTAGTCACTTATGATAAA<br>GAAAATGGCATGCACAAAAAAGTATTTTATAGTTTTATCGATGATAAAAATCACAATAAAA<br>AACTGCTAGTTATTAGAACGAAAGGTACCATTGCTGGTCAATATAGAGTTTATAGCGAA<br>GAAGGTGCTAACAAAAGTGGTTTAGCCTGGCCTTCAGCCTTTAAGGTACAGTTGCAAC<br>TACCTGATAATGAAGTAGCTCAAATATCTGATTACTATCCAAGAAATTCGATTGATACAAA<br>AGAGTATATGAGTACTTTAACTTATGGATTCAACGGTAATGTTACTGGTGATGATACAGG<br>AAAAATTGGCGGCCTTATTGGTGCAAATGTTTCGATTGGTCATACACTGAAATATGTTC<br>AACCTGATTTCAAAACAATTTTAGAGAGCCCAACTGATAAAAAAGTAGGCTGGAAAGT<br>GATATTTAACAATATGGTGAATCAAAATTGGGGACCATATGATAGAGATTCTTGGAACCC<br>GGTATATGGCAATCAACTTTTCATGAAAACTAGAAATGGTTCTATGAAAGCAGCAGATA<br>ACTTCCTTGATCCTAACAAAGCAAGTTCTCTATTATCTTCAGGGTTTTCACCAGACTTC<br>GCTACAGTTATTACTATGGATAGAAAAGCATCCAAACAACAAACAAATATAGATGTAATAT<br>ACGAACGAGTTCGTGATGATTACCAATTGCATTGGACTTCAACAAATTGGAAAGGTAC<br>CAATACTAAAGATAAATGGACAGATCGTTCTTCAGAAAGATATAAAATCGATTGGGAAAA<br>AGAAGAAATGACAAATGCTCCCGGGGGGGGTTCTCATCATCATCATCATCATGAATTC<br>ATGAGTAAAGGAGAAGAACTTTTCACTGGAGTTGTCCCAATTCTTGTTGAATTAGATGG<br>TGATGTTAATGGGCACAAATTTTCTGTCCGTGGAGAGGGTGAAGGTGATGCAACAAAC<br>GGAAAACTTACCCTTAAATTTATTTGCACTACTGGAAAACTACCTGTTCCATGGCCAAC<br>ACTTGTCACTACTTTAACTTATGGTGTTCAATGCTTTTCCCGTTATCCGGATCACATGAA<br>ACGGCATGACTTTTTCAAGAGTGCCATGCCCGAAGGTTATGTACAGGAACGCACTATA<br>TCTTTCAAAGATGACGGGACCTACAAGACGCGTGCTGAAGTCAAGTTTGAAGGTGATA<br>CCCTTGTTAATCGTATCGAGTTAAAAGGTATTGATTTTAAAGAAGATGGAAACATTCTCG<br>GACACAAACTCGAGTACAACTTTAACTCACACAATGTATACATCACGGCAGACAAACAA<br>AAGAATGGAATCAAAGCTAACTTCAAAATTCGCCACAACGTTGAAGATGGATCCGTTC<br>AACTAGCAGACCATTATCAACAAAATACTCCAATTGGCGATGGCCCTGTCCTTTTACCA<br>GACAACCATTACCTGTCGACACAATCTGTCCTTTCGAAAGATCCCAACGAAAAGCGTG |

| |
|---|
| ACCACATGGTCCTTCTTGAGTTTGTAACTGCTGCTGGGATTACACATGGCATGGATGA<br>GCTCTACAAATAA |
| **3. pET15b-LacOO_sfGFP**<br>TAATACGACTCACTATAGGGAGAGGAATTGTGAGCGGATAACAATTCCATAATAGATTC<br>AAGGAATTGTGAGCGGATAACAATTCCCCTCTAGAAATAATTTTGTTTAACTTTAAGAAG<br>GAGATATACATATGTCCAAAGGAGAAGAGCTGTTCACTGGAGTGGTACCAATACTTGT<br>GGAGTTGGACGGAGATGTGAACGGACACAAATTTTCAGTCCGCGGGGAGGGGGAAG<br>GGGATGCTACTATTGGCAAGCTGACGCTCAAATTCATCTGTACCACCGGAAAACTCCC<br>TGTACCCTGGCCCACACTGGTGACAACTCTGACTTACGGCGTGCAATGTTTTAGCCG<br>ATACCCAGACCACATGAAGAGGCACGACTTTTTCAAAAGCGCAATGCCTGAAGGATAC<br>GTACAGGAAAGGACCATTTCTTTTAAAGACGACGGGAAGTACAAAACCCGGGCAGTG<br>GTGAAGTTTGAGGGCGATACCCTCGTCAATAGGATCGAATTGAAGGGAACTGACTTCA<br>AAGAAGATGGCAACATCCTGGGTCACAAGCTTGAGTATAACTTTAACTCCCACAACGT<br>GTATATTACAGCCGACAAACAGAAGAATGGAATTAAGGCTAACTTCACTGTCAGACACA<br>ATGTCGAAGATGGCTCCGTGCAGCTCGCCGATCACTATCAACAGAATACTCCTATCGG<br>GGACGGCCCAGTCCTGCTGCCCGACAACCACTACCTGAGTACCCAGACTGTTCTGA<br>GCAAAGATCCGAACGAGAAGCGCGACCACATGGTGCTGCATGAGTATGTCAACGCTG<br>CGGGAATTACCCTCGGCATGGACGAGCTGTACAAGTAA |
